# Capture and Release Driven by Reversible Compaction of Silicified DNA Origami Crystals in Water–Ethanol Mixtures

**DOI:** 10.64898/2026.12.08.772244

**Authors:** Anna V. Baptist, Theresa Kammerbauer, Natalie Kammerer, Bert Nickel, Amelie Heuer-Jungemann

**Affiliations:** Faculty of Chemistry and Chemical Biology, TU Dortmund and Research Center One Health Ruhr, Germany; Max Planck Institute of Biochemistry and Center for Nanoscience (CeNS), Munich, Germany; Department of Physics and Center for Nanoscience (CeNS), Ludwig-Maximilians-Universität, Munich, Germany

**Keywords:** DNA origami crystals, silicification, cargo transport, organic solvents

## Abstract

DNA origami crystals possess defined unit cells and porosity, which enable the hosting of different cargos, but their use is typically limited to aqueous solvents. Here, we use electron microscopy, confocal light microscopy, and small angle X-ray scattering to show that DNA origami crystals, stabilized through silicification, can reversibly contract upon exposure to ethanol while preserving the overall morphology of the silicified crystals and simultaneously enabling the entrapment of macromolecular cargo such as dextrans of different molecular weight. After rehydration and crystal expansion, smaller dextrans are efficiently released in an aqueous environment. Our findings thus present a reversible, solvent-triggered mechanism for cargo capture and release in silicified DNA origami crystals, enabling confinement and transport of molecules across different solvent environments.

## Introduction

The ability to transfer functional (bio-macro-)molecules across different solvents remains an important challenge in materials science and chemical processing, because most of these molecules rely on aqueous environments to maintain their native structure, solubility, and function. Instead, organic solvents play a central role in synthetic chemistry and biocatalysis, where they are used to tune reaction environments, improve the solubility of hydrophobic substrates and influence reaction equilibria. Yet many functional macromolecules exhibit limited stability and solubility in organic solvents. [1], [2], [3], [4], [5]

Stimuli-responsive carrier materials capable of controlled entrapment and transport of such sensitive cargo across solvents, followed by controlled release are therefore highly desirable for the advancement of hybrid processing schemes. A variety of different potential host materials at the nano and micro-scale are capable of undergoing suited structural or functional transitions such as swelling, collapse, disassembly, aggregation, phase transitions, or morphological reconfiguration in response to certain stimuli. These transformations are key for functional properties such as carrier capture and release. Polymer-based hydrogels in particular, represent a prominent and suitable class of responsive systems due to their high water content, tunable mechanical properties, and biocompatibility. However, these systems also present several challenges and limitations such as e.g. mechanical weakness or slow response times in bulk systems. Furthermore, achieving precise control over responsiveness and reproducibility, especially in complex, multi-stimuli environments, often remains difficult. [6], [7], [8], [9], [10], [11]

In the past years, new responsive systems have been developed to overcome these limitations, including lipid-based and soft matter assemblies or hybrid architectures. In particular DNA-based materials like DNA origami [12] have become highly attractive due to their precise programmability, accurate addressability and designable stimuli-responsive behaviour. Dynamic structural transformations in DNA nanostructures can typically be achieved through mechanisms like strand displacement reactions, aptamer–ligand binding, or the inclusion of environmentally sensitive motifs (e.g., i-motifs or G-quadruplexes), enabling controlled transitions between distinct structural states. [13], [14] In this way, hinges, switches or reconfigurable nanopores have been fabricated. [15], [16], [17] Extending this feature beyond single nanostructures, the DNA origami technique further enables the formation of µm-sized superstructures such as 3D crystals with large unit cells and controlled porosity. [18], [19], [20] Such structures provide accessible cavities and solvent channels suitable for the hosting of larger cargo molecules such as proteins or other biopolymers. [21] Importantly, DNA origami crystals are especially promising as their mechanical and structural properties can be controlled via flexible single-stranded connections, resulting in responsive porous materials with controllable structural dynamics. [22], [23]

To make such DNA origami-based systems suitable for materials processing-relevant applications in harsh conditions beyond aqueous environments, silicification has emerged as an attractive and effective strategy to protect DNA origami from degradation and disassembly. [24], [25], [26] Importantly, silicification can be used to selectively stabilize double-stranded regions of DNA origami structures, while leaving single-stranded (ss) DNA regions uncoated and thus flexible and responsive to stimuli. We previously showed that this feature can be used to create cubic DNA origami crystals from silicified monomers, where the single stranded connector regions between monomers remain functional for hybridization.[27] To date, using this feature to achieve silicified crystals, which could act as responsive host systems for cargo transport across different solvents, has remained largely unexplored.

Here, we explore the structural consistency of silicified DNA origami crystals as solvent-responsive host materials undergoing large and reversible structural transformations in organic solvents such as ethanol. The structural transformation changes induced upon exposure to different ethanol-water mixtures were analyzed by transmission electron microscopy (TEM), confocal microscopy and small angle X-ray scattering (SAXS). Upon incubation in ethanol-containing solutions, we observe a strong reduction of the outer crystal size. Initially the lattice is compressed, however, later compact stages are characterized by an amorphous structure. Importantly, we show that this compaction is fully reversible and the crystalline order restores after rehydration. This solvent driven transition can be harnessed for the capture and subsequent release of macromolecules. Using differently sized dextrans as guest cargo, we verify that the contracted guest-host system in an organic solvent is able to fully release the guest cargo upon rehydration in aqueous buffer. These observations indicate that silicified DNA origami crystals can assist in the transport of macromolecular cargo across solvent borders. We anticipate that the transfer of functional biomolecules out of aqueous solvents into organic solvents and back opens up new possibilities in processing biomolecules with glove box-based fabrication schemes, which almost always exclude the presence of aqueous solvents.

## Results and Discussion

To create stable, porous, responsive host systems capable of cargo capture and release, we assembled cubic DNA origami crystals with average edge lengths of ca. 5 µm from octahedral monomers connected through sticky ends containing flexible 22T ssDNA linker regions (see **Figure S1** for the design). This well-characterized DNA crystal architecture is an excellent model host system. [19], [21] Importantly, we previously demonstrated that the silicification of the octahedral monomers prior to crystal assembly effectively increases structural stability of the monomers while preserving the flexible interconnecting linker regions, resulting in a highly robust, yet potentially responsive hybrid crystal. [27]

In order to initially confirm the responsiveness of the crystals with silicified building blocks, we investigated the effect of different MgCl_2_ concentrations on the lattice constant using SAXS (**Figure S2**). Increasing the MgCl_2_ concentration from 25 to 250 mM led to a contraction of the lattice consistent with increased electrostatic screening, as expected. Lower MgCl_2_ concentrations, on the other hand, resulted in lattice expansion and eventually crystal disassembly (see **Figure S2c**).

Based on these findings and on the results from a previous study on bare (non-silicified) crystal structures [23], we anticipated that the exposure to significant concentrations of an organic solvent such as ethanol, which strongly alter the dielectric environment and hydration of DNA [28], could lead to an even more pronounced structural contraction. To test this hypothesis, we exposed the hybrid crystals to different ethanol-water mixtures containing 25 mM MgCl_2_ and studied their behaviour using SAXS (**Figure 1**). ^1^

**Figure 1:**
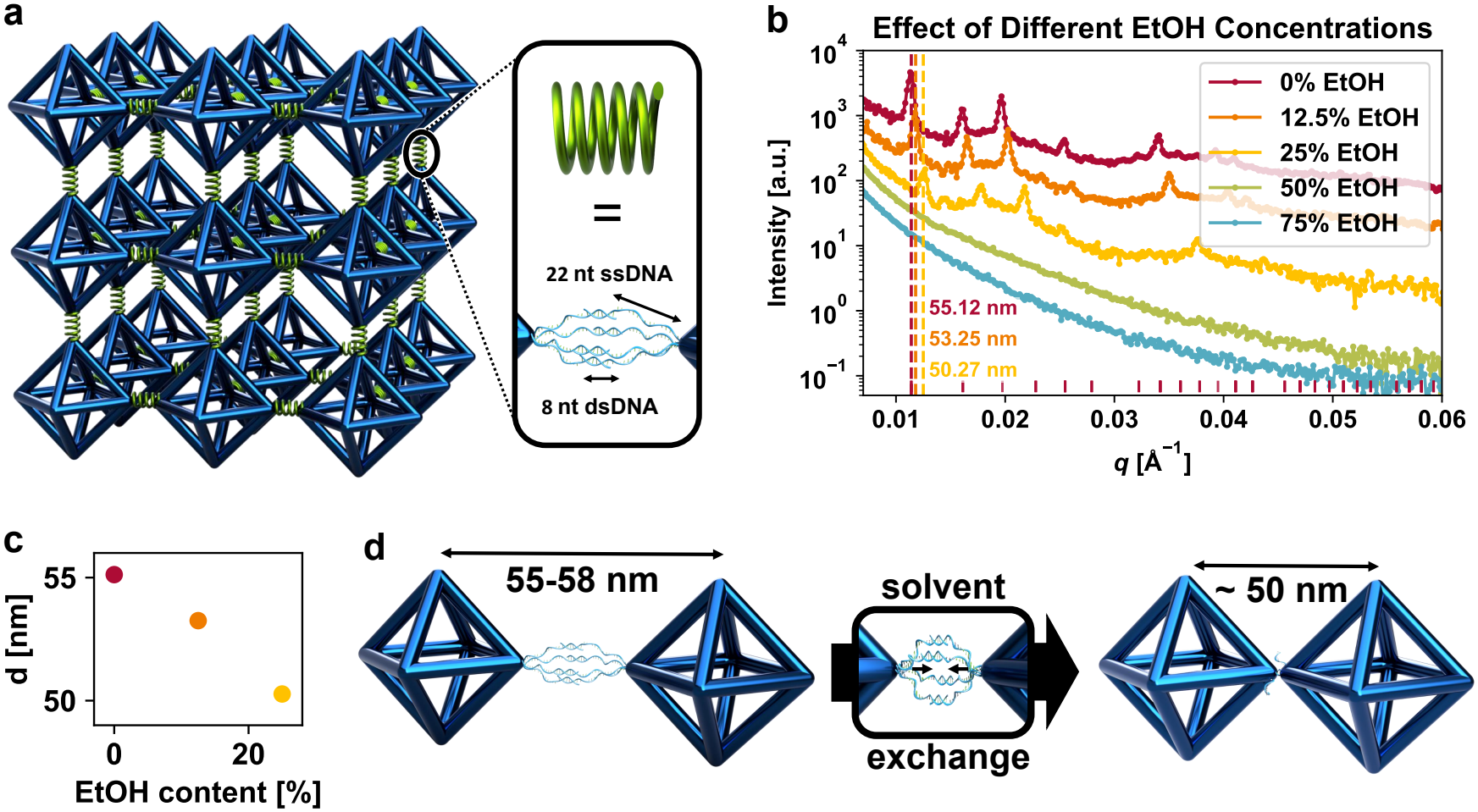
Ethanol-induced lattice contraction of DNA origami crystals revealed by SAXS. (a) Schematic illustration of the cubic DNA origami crystal composed of silicified octahedral monomers interconnected by non-silicified DNA linkers. (b) SAXS patterns of crystals equilibrated for at least 24 h in varying ethanol concentrations (0–75%). Well-defined Bragg peaks are observed up to 25% ethanol, whereas crystalline order is lost at 50% and 75%. Red lines indicate the calculated peak positions for a cubic (sc) lattice with a lattice constant of 55.1 nm. Intensities were scaled for improved visual clarity. (c) Lattice constant as a function of ethanol concentration demonstrating a pronounced lattice contraction with increasing ethanol content. (d) Proposed schematic model illustrating the lattice contraction driven by shortening of the flexible DNA linkers, bringing neighboring octahedral monomers progressively closer until corner-to-corner/vertex-to-vertex contact is reached.

To study the effect of exposure to ethanol on the silicified octahedral monomers themselves, they were also incubated in a 50% ethanol water mixture for 12 h. Encouragingly, the SAXS signal remained unchanged, see **Figure S3**. While bare DNA origami monomers have also previously been shown to tolerate high ethanol concentrations [29], the ultrathin silica coating here provides additional stabilization against structural deformation in organic solvent-containing environments. [30] This confirms that the structural changes observed previously for the origami crystal are solely due to different arrangements of the silicified octahedral monomers (**Figure S3**), but not due to changes in the monomers themselves.

Next, in order to assess whether the silicification of the monomers also affects the connection regions and thus the behaviour of the crystal structures when exposed to ethanol, we also incubated bare crystals in a solution with 75% ethanol and analyzed the results using confocal microscopy and TEM (see **Figure S4**). The results show a strong contraction similar to the samples with silicified monomers, suggesting that the ultrathin silicification only has a strong stabilizing effect on the octahedral monomers, but not on the connection regions.

We thus attribute the initial structural changes predominantly to the ssDNA spacer regions starting to coil up in ethanol (see e.g. [31]), pulling the octahedral monomers closer together. Unlike free DNA, the highly interconnected silicified crystal network cannot undergo unrestricted polymer-like collapse due to the rigid, silicified monomers and the topological constraints imposed by the crystal architecture. This was further investigated by introducing thicker silica coatings and fully silicifying the entire crystal (see discussion in SI, as well as **Figures S5** and **S6**). We hypothesize that the lattice constant further decreases with increasing ethanol content until a minimal spacing between neighboring octahedra in the simple cubic lattice is reached (vertex-to-vertex configuration). A further increase in the ethanol concentration then leads to the loss of long-range crystalline order, likely caused by a partial rupture of the connections between the octahedra, which allows for the formation of a more dense packing of the octahedra in an amorphous structure, which almost always beats the low packing efficiency of a cubic phase (unless the particles themselves are cubes). As the concentration of ethanol increases, the altered dielectric environment that involves counterion condensation in the structures and changes in the hydration shell of the DNA [32], [33] effectively results in a stronger screening of the charges of the DNA backbone and an increased compaction force on the crystal, forcing the octahedra even closer together and promoting the observed transition into an amorphous structure.

To obtain further insights into the kinetics of crystal lattice contraction and to identify the lattice constant upon which the lattice converts to the amorphous phase, we exposed crystals to 50% and 75% ethanol (**Figure 2**) and followed their transformation via time-resolved SAXS. A gradual shift towards higher q-values was observed, indicating a reduction of the lattice constant from 57 nm to 50 nm over the course of around 90 min for samples exposed to solutions containing 50% ethanol. After this time, the Bragg peaks disappeared. For samples exposed to 75% ethanol, the decrease of the lattice constant to 50 nm and the transition to an amorphous structure occurred already after 14-17 min. We attribute the accelerated contraction of crystals in 75% ethanol to the the stronger and more rapid dehydration of the flexible ssDNA spacer regions at higher ethanol content. [31] Interestingly, 50 nm was the minimal lattice constant of the simple cubic lattice. This length scale corresponds to a configuration in which neighbouring octahedra are positioned directly next to each other (40 nm + width of the 6HBs), in a vertex-to-vertex arrangement (see scheme in **Figure 1d**). Thus, the time-resolved data provide evidence that the exposure of the crystals to ethanol first induces the full condensation of the spacer regions down to a minimal inter-monomer distance in the simple cubic lattice. Since a further decrease of the spacing between the monomers in a vertex-to-vertex architecture is not possible, a disruption of some connections between octahedra seems plausible. High proportions of ethanol cause the contracting force mainly by dehydration, changes in the local ionic atmosphere and presumably gain in solvent entropy due to counterion and water release (counterion condensation on the DNA). [34], [32], [33] We hypothesize that the octahedra are forced into a more edge-to-edge configuration and are shifted relative to each other. This re-orientation appears to happen in an uncoordinated way since no lattice order (also no close-packed lattice type) is visible in the scattering profiles. This is quite common in pressure jumps in comparable systems (e.g. colloidal crystals or zeolites) where it has been found that rapid external perturbations frequently produce (partially) disordered intermediate states, while close-packed and highly ordered phases emerge only after longer times; it is therefore conceivable that a denser crystalline packing exists which would potentially require considerably longer annealing times of e.g. weeks or months for defect relaxation and lattice reorganization. [35], [36], [37], [38]

**Figure 2:**
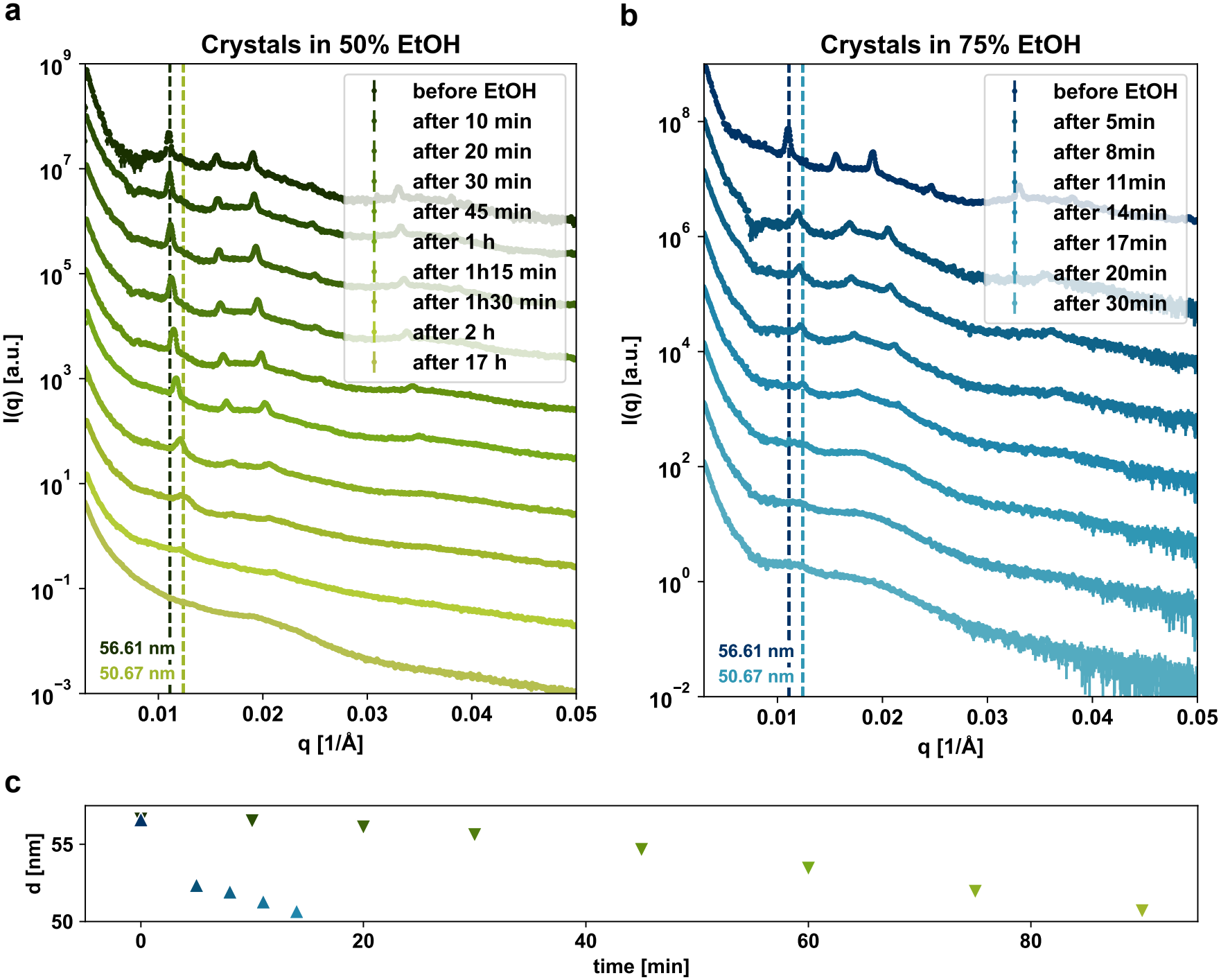
Time-resolved SAXS data for Crystals in ethanol. **(a)** 50% ethanol and (b) 75% ethanol. Intensities were scaled for improved visual clarity. (c) Evolution of the lattice constant as a function of time for 50% ethanol (green) and 75% ethanol (blue).

Next we investigated whether the compaction and loss of crystallinity is reversible upon rehydration in aqueous buffer. Samples were first exposed to 75% ethanol and allowed to contract, followed by solvent exchange to aqueous buffer. Time-resolved SAXS data reveal a (partial) reappearance of the Bragg peaks at a reduced intensity and thus a partial recovery of the lattice order already several minutes after the resuspension of the crystal sample in standard aqueous buffer. From the data, a similar, albeit slightly larger, lattice constant (60.7 nm) of the re-established crystalline structures can be derived (**Figure 3a**). We attribute this to a reduced amount of divalent cations available in the system owing to the experimental conditions. Corresponding TEM images from samples after an extended incubation in aqueous buffer for 2 d or after moderate heating to 41°C clearly show ordered edge regions (see **Figure 3b**). This suggests that in the compacted state, the structures remain in a weakly associated, kinetically accessible state from which the crystalline order can be restored. However, this recovery takes time, i.e. crystals after exposure to 75% ethanol and subsequent rehydration in aqueous buffer for 24 h still exhibit seemingly unordered edge regions (see **Figure 3b**), suggesting that a fully ordered crystal lattice has not been reached yet. Together, these observations indicate that the restructuring and recovery kinetics of the hybrid crystal frameworks can be modulated through external parameters such as e.g. temperature.

**Figure 3:**
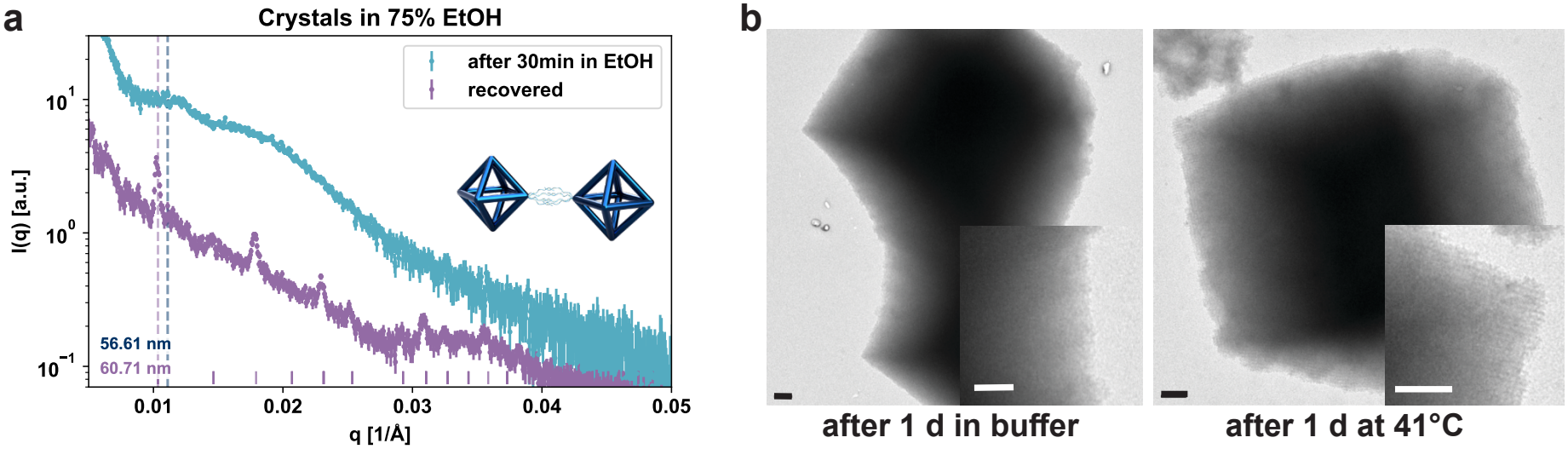
Reversibility of the ethanol-induced structural changes. (a) SAXS patterns of DNA origami crystals after 30 min exposure to ethanol and after recovery. For recovery, the supernatant ethanol above the sedimented crystals was replaced by buffer, and SAXS data were collected again after approximately 5 min, which appears to be sufficient for buffer diffusion into the concentrated crystal phase. The dark blue line indicates the Bragg peak position of the original crystals prior to ethanol exposure (SAXS curve not shown). Purple lines indicate the calculated peak positions for a cubic (simple cubic) lattice with a lattice constant of 60.7 nm. Intensities were scaled for improved visual clarity. (b) TEM images showing the overall structure of crystals after their resuspension and subsequent incubation in buffer solution at room temperature (left) or at 41°C (right) for 1 d. The additional heating to 41°C led to an increase in lattice order (see insets). Scale bars: 0.5 µm.

To investigate how these solvent-induced structural transformations manifest on the microscale, we analyzed the morphology and dimensions of the whole crystals using confocal microscopy. Crystal samples were attached to a microscopy slide and exposed to different concentrations of ethanol. Representative images and the corresponding data analysis (measurements of the crystal edge lengths) from confocal microscopy are depicted in **Figure 4** and **Figure S7**. Despite the SAXS data revealing a complete loss of crystalline order, we observe structures with an overall cubic shape. The crystals were found to be strongly contracted, with the extent of the contraction depending on the amount of ethanol in the solution in agreement with the SAXS data. A maximal shrinkage down to 41% of the original average crystal size (determined by the edge length) was observed after incubation in 90% ethanol (overnight). Both TEM micrographs and brightfield microscopy images show highly dense, contracted crystals, leading to a drastically increased contrast in the respective images. After removal of the ethanol and subsequent rehydration of the crystals for 1 d, we found a near complete re-expansion to 80-90% of the original average size.

**Figure 4:**
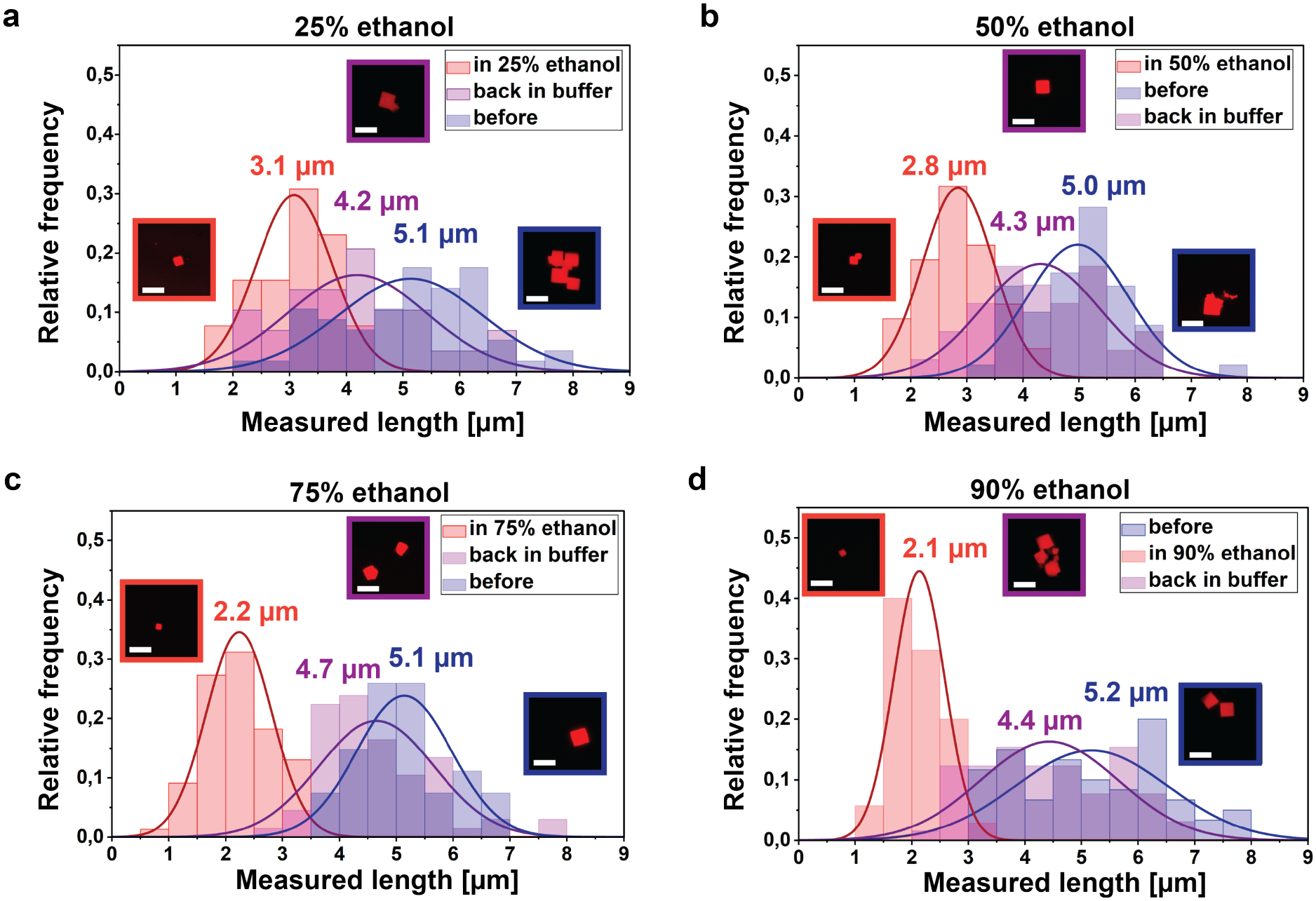
Confocal microscopy data showing the strong contraction of the crystals upon exposure to ethanol. Histograms and representative images from confocal microscopy for crystal samples before and after exposure to an ethanol-containing solution and after re-suspension in buffer overnight. N *≥* 25. (a) 25% ethanol (5.1 µm *±* 1.3 µm *→* 3.1 µm *±* 0.7 µm *→* 4.2 µm *±* 1.2 µm), (b) 50% ethanol (5.0 µm *±* 1.1 µm *→* 2.8 µm *±* 0.6 µm *→* 4.3 µm *±* 0.9 µm), (c) 75% ethanol (5.1 µm *±* 0.8 µm *→* 2.2 µm *±* 0.6 µm *→* 4.7 µm *±* 1.0 µm) and (d) 90% ethanol (5.2 µm *±* 1.3 µm *→* 2.1 µm *±* 0.4 µm *→* 4.4 µm *±* 1.2 µm). Scale bars: 10 µm.

The extraordinarily high density of contracted crystals observed in the brightfield microscopy and TEM images strongly supports the suggested rearrangement of the octahedra within the crystal structure towards a more space-filling, albeit disordered, configuration, in agreement with a loss of diffraction peaks observed in the SAXS data. Strikingly, despite the strong reorganization of the internal crystal structure into an amorphous object, the overall cubic shape is maintained. Interestingly, such a phenomenon has also been observed in CsPbBr_3_ perovskite nanocrystals, which can transform between different phases or compositions while keeping their original (cubic) morphology. [39], [40], [41]

To assess whether this response can also be triggered by other solvents, we exposed the hybrid crystals to methanol, isopropanol and acetone (**Figure S8**), where a similar compaction was observed. We note that the dielectric constant of the solvent rather than the respective relative polarity (compared to water) appears to correlate quantitatively with the strength of the contraction effect.

Having established the reversible solvent-induced structural transformation of the hybrid crystals, we next investigated their application as a cargo capture and release system. As a representative/model cargo, we used FITC-modified dextrans with two different sizes (10 kDa and 250 kDa). As can be seen in the confocal microscopy images in **Figure 5**, the smaller 10 kDa dextrans partially enter the crystal architecture already in the buffer solution (prior to ethanol exposure and compaction), whereas the much larger and bulkier 250 kDa dextrans mostly stay outside the crystal structures, consistent with size-dependent access to the crystal pore network. After exposure of the samples to 75% ethanol, a strong compaction of the crystals could be observed, accompanied by an effective capture of both the smaller and the larger dextran cargo. In control experiments without crystals, dextrans formed globular aggregates in high ethanol concentrations **(Figure S9**) due to their lower solubility in ethanol. We thus hypothesized that the ability of the origami crystals to capture also the larger dextrans results from a combination of crystal contraction and ethanol-induced dextran compaction/aggregation. After resuspension in aqueous buffer for 1 d, crystals were additionally incubated at 41°C for another day to ensure full re-expansion. As can be seen from **Figure 5**, the heating step was required to ensure efficient release of the smaller dextrans. While the 10 kDa dextrans could be successfully released from the crystal structures, showing no signs of residual aggregation, a large proportion of the much larger 250 kDa dextrans remained captured inside the crystals despite the re-expansion of the crystal structures and the re-established order. We hypothesize that upon rehydration, the captured dextrans also expanded again, hindering them from leaving the crystal cavities. Our findings demonstrate that reversible solvent-induced restructuring of silicified DNA origami crystals can be directly harnessed for the confinement and subsequent release of macromolecular cargo or for its transport / storage (depending on the cargo size) under solvent conditions that induce strong compaction or aggregation in free solution.

**Figure 5:**
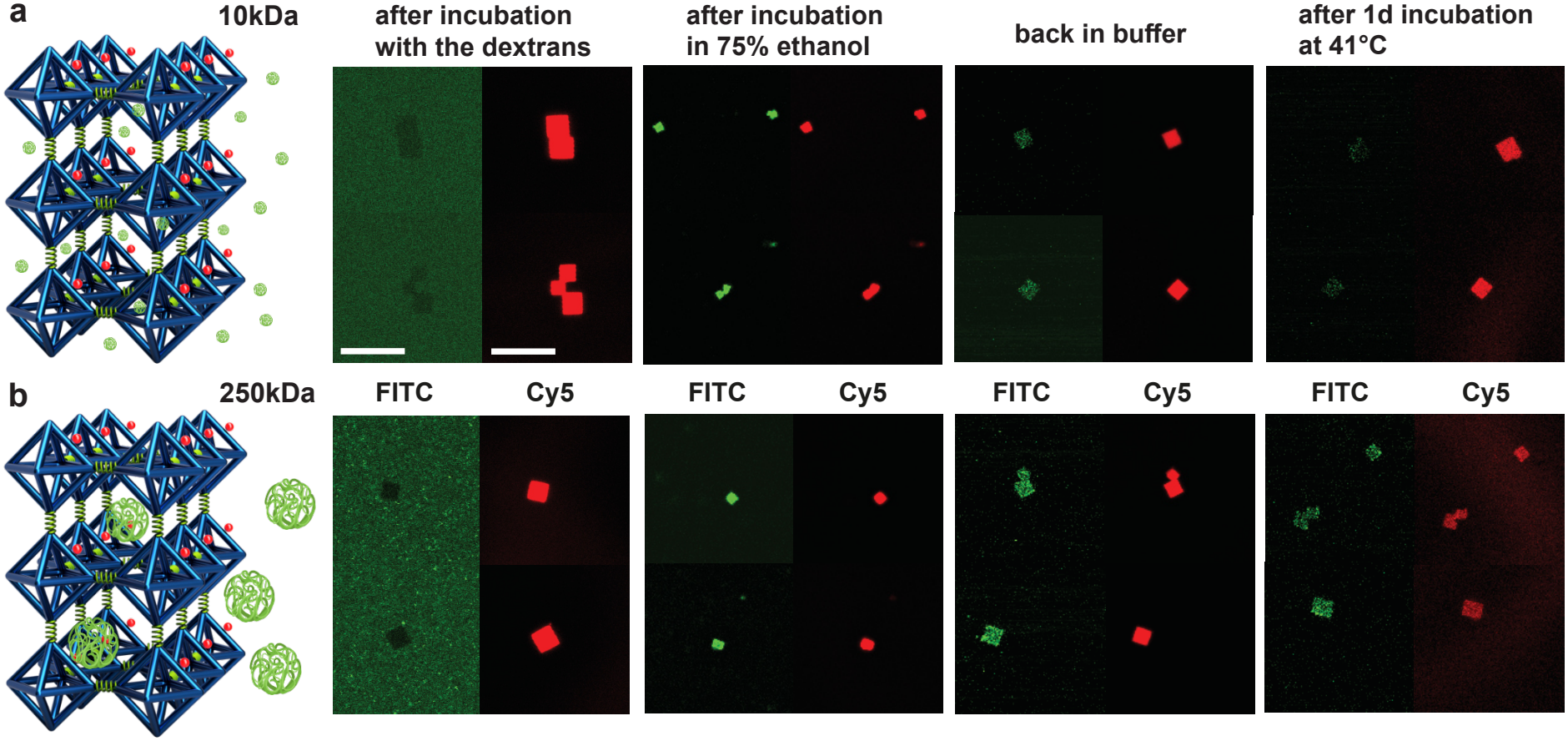
Capture and release of FITC-labeled dextrans. Representative confocal microscopy images of DNA origami crystals from silicified monomers (Cy5-labeled, red) together with FITC-labeled dextrans (green) with molecular weights of (a) 10 kDa and (b) 250 kDa. The images show the crystal sizes and the presence of dextrans after exposure to 75% ethanol, followed by resuspension in standard buffer and incubation of the samples at 41°C for 1 d. Scale bars: 20 µm.

## Conclusion

In summary, we demonstrated that silicified DNA origami crystals can act as responsive materials undergoing strong structural transformations in response to organic solvents such as ethanol. SAXS and microscopy analysis revealed that exposure to high concentrations of ethanol induces progressive contraction of the crystals, ultimately resulting in a loss of internal crystalline order, while still maintaining an overall cubic crystal morphology. Importantly, this solvent-induced compaction was reversible upon rehydration in aqueous buffer, allowing a recovery of the crystalline order.

The reversibility of the investigated effect and the robustness of the silicified building blocks make these hybrid crystals highly interesting for a variety of potential applications involving the capture of macromolecules in aqueous solutions, transfer of these molecules through otherwise incompatible solvent conditions, and subsequent release in aqueous solution, as demonstrated here for dextrans. More broadly, these findings highlight the potential of silicified DNA origami superstructures as dynamically reconfigurable hybrid materials for solvent-responsive molecular transport, adaptive compartmentalization, and the transient confinement of biomacromolecules under challenging solvent conditions, similar to protective microenvironments explored in porous inorganic frameworks such as MOFs and COFs. [42], [43]

## Experimental Methods

### Folding and purification of octahedral DNA origami monomers

The DNA origami octahedra used here were designed using the TALOS [44] and CaDNAno [45] softwares.

The folding of the octahedra was carried out using 20 nM of the scaffold p7249 and 100 nM of each staple strand in buffer containing 40 mM Tris, 20 mM acetic acid, 1 mM EDTA (pH = 8.0) and 15 mM MgCl_2_. Two separate mixtures were prepared, containing the two different sets of end staples (type A or type B). The mixtures were heated to 95°C and held at this temperature for 1 min and then cooled down to 20 °C over a period of 20 h. The fully assembled DNA origami nanostructures were purified from excess staple strands via ultrafiltration (Amicon centrifugal filter units, 0.5 ml, 100 kDa cut-off). The folding mixtures were loaded into pre-wetted filter units (type A and B separately, 250 µL per filter unit together with 250 µL of fresh buffer) and centrifuged at 2,000 rcf for 20 min. The centrifugal steps were repeated 5 times, whereby fresh buffer (1 x TAE, 7.5 mM MgCl_2_, 400 µL) was added in every step. Finally, the DNA origami were eluted by placing the inverted filter unit into a new collection tube and spinning the tube for 8 min at 2,000 rcf.

The successful folding of the octahedral nanostructures was confirmed by TEM imaging.

### Polymerization of octahedral DNA origami monomers / DNA origami crystal formation

Assembly of cubic crystals from octahedral DNA origami monomers was achieved by mixing the two different monomer types (A and B, at least 15 nM each, either both bare or both silicified) in a 1 x TAE buffer containing 25 mM MgCl_2_. The reaction mixture (total volume 40 µl) was heated to 48 °C for 1 h and then slowly and gradually cooled down to 20 °C over a period of around 70 h (-1 °C per 150 min).

### Silicification of DNA origami octahedra (monomers)

The silicification of octahedral DNA origami monomers was performed similarly to the procedure described previously. 50 µL of purified DNA origami sample were prepared at a concentration of 50 nM in buffer containing 1 x TAE, 7.5 mM MgCl_2_ in a round-bottom Eppendorf tube. The tube was placed on a thermo shaker and the first silica precursor TMAPS (TCI, diluted 1:19 in methanol) was added to the solution in a 6-fold molar excess to the number of nucleobases. After one minute of shaking at 400 rpm at 21 °C, the second silica precursor TEOS (Sigma Aldrich, diluted 1:9 in methanol) was added to the sample in a 15-fold molar excess to the number of nucleobases. The reaction mixture was left on the thermo shaker for 15 min at 400 rpm and was then transferred to a V-bottom tube and put on a tube revolver rotator (Thermo Scientific) and rotated at 40 rpm at room temperature (21°C) for 6 h. Subsequently, the sample was purified from excess silica via buffer exchange in spin filtration columns (Zeba Spin Desalting Columns, 0.5 mL, 40 kDa cut-off). After the storage solution was eluted from the spin columns (1,500 rcf, 1 - 2 min), they were washed three times with fresh buffer (1 x TAE, 7.5 mM MgCl_2_). Then, the spin columns were placed in a fresh collection tube and the sample was added into the columns. After centrifugation at 1,500 rcf for 2 min, the eluted sample was collected.

### Silicification of DNA origami crystals made from octahedral monomers

A sample with freshly polymerized DNA origami crystals (40 µl, 30 nM monomers) was put into a round-bottom tube and the tube was placed on a thermo shaker at 4 °C and shaken at 700 rpm. 0.3 µl (thin coating) / 0.75 µl (thick coating) of the first silica precursor TMAPS (diluted 1:9 in methanol) were added to the solution and the sample was left shaking for 30 min. Then, 0.3 µl (thin coating) / 0.75 µl (thick coating) of the second silica precursor TEOS were added to the sample and the shaking was continued for another 210 min. Then, the temperature was increased to 10 °C, while the shaking speed was kept at 700 rpm for another 2 h. After that, the temperature was further raised to 16 °C and the shaking was continued for 2 h. Following that, the temperature was increased to room temperature (21 °C) and the shaking speed was reduced to 300 rpm. Then, the sample was left shaking overnight (16 h, total time 24 h).

For the purification of the silicified crystals, the sample was transferred to a V-bottom tube and 300 µl of buffer solution were added. Then, the sample was left undisturbed, so that the silicified crystals can sediment at the bottom of the tube. In one washing step, the supernatant (ca. 300 µl) was carefully removed from the top of the solution, followed by a refilling of the buffer solution. For each sample, at least 3 washing steps were carried out. Buffer exchange into organic solvent-containing solutions was performed similarly, by letting the crystals sediment, removing the supernatant and re-filling with the new solution. It should be noted that the remaining liquid in the tubes after supernatant removal has to be taken into account for the preparations of e.g. ethanol-containing solutions.

### Transmission Electron Microscopy

#### Monomers

A DNA origami sample (10 µl, 10 nM) was applied to a carbon-coated copper grid (300-mesh, Plano GmbH) that had been plasma-cleaned for 30 s. Silicified DNA origami samples were incubated on the TEM grids for 6-8 min. In the next step, the remaining solution was carefully removed from the grid using filter paper and the grid was washed with MilliQ water (5 µl each) twice and dried in air before imaging.

#### Crystals

The DNA origami crystals were collected from the bottom of a tube and the sample (10 µL) was then incubated on a plasma-cleaned (30 s) TEM grid for 45 to 55 min. Subsequently, the remaining liquid was carefully removed with filter paper and the grid was washed twice with MilliQ water (5 µl each) and then air-dried before imaging. If the crystals were taken from a solution containing a significant amount of organic solvent, the incubation time of the samples on the crystals was shortened due to the accelerated evaporation of the liquid (the grid should not dry completely before washing/staining). Staining was performed by applying 5 µl of a 2% uranyl formate solution to the grids for 10 to 15 s (only rarely done during this study), before removing the liquid with a filter paper.

All images were recorded on a Jeol-JEM-1230 TEM operating at an accelerating voltage of 80 kV with a Gatan Orius SC1000 digital camera (software: Gatan DigitalMicrograph). The images were subsequently analyzed using the ImageJ software.

### Preparation of crystal slices

In agarose: The silicified DNA origami crystals were collected from the bottom of a tube (10 µl) and placed into a fresh V-bottom tube. A solution containing 4% agarose was prepared and kept on a heat plate for a few minutes to avoid solidification and remove as much air as possible from the solution. Subsequently, approximately 100 µl of the agarose solution were carefully poured into the tube that contained the sample in order to encapsulate the DNA origami crystals in the agarose. Then, the sample was left at room temperature for full solidification. In the next step, small cubes (2 mm x 2 mm x 2 mm) containing the crystals were cut out. These cubes were then successively immersed in increasing amounts of ethanol (30%, 50%, 70%, 96%, 2x 100%) for 20 min per step, followed by the embedding in Spurr’s low viscosity embedding medium according to the manual. After the embedding, the crystals were localized in the resin block and a small pyramid (500 µm x 500 µm) was trimmed using a razorblade. Then, slices with a thickness of about 50 nm to 60 nm were cut from these pyramids with a Diatome Diamond Knife (Ultra 45°) using an Ultramicrotome (Leica UC6). The resulting slices were collected on Formvar coated copper slot grids (Plano GmbH).

### Confocal microscopy

The samples for confocal microscopy were prepared in a six-channel ibidi slide. First, 100 µl of BSA-biotin (1 mg/mL, dissolved in buffer containing 10 mM Tris, 100 mM NaCl, pH 8) were incubated in each channel for 10 min, followed by washing with 450 µl of buffer. After that, 100 µl of neutravidin (0.5 mg/mL in buffer containing 10 mM Tris, 100 mM NaCl, pH 8) were added to the channels for 10 min. Following this, the channels were washed with 300 µl of buffer containing 10 mM Tris and 100 mM NaCl and then with 450 µl of buffer containing 1 x TAE and 25 mM MgCl_2_. In the next step, the biotinylated DNA origami samples were incubated in the channels for 30 min. Subsequently, the channels were flushed with 450 µl buffer (1 x TAE, 25 mM MgCl_2_) and the slide was kept in the dark until the imaging.

The imaging was carried out on a Leica Stellaris 5 confocal microscope with a 63x oil-immersion objective. The obtained images were analyzed with the Fiji Software [46]. For each crystal sample, at least 25 crystals were imaged and measured (N *≥* 25).

### Small-angle X-ray scattering (SAXS)

#### Sample preparation

For SAXS samples, between 4 and 8 sample aliquots (40 µl, 30 nM original monomer conc.) containing DNA origami crystals were combined in one tube. After the sedimentation of the crystals, most of the liquid was carefully removed from the surface. In that way, a concentrated crystal sample can be obtained.

#### Synchrotron SAXS experiments

Most SAXS measurements were performed at the Deutsches Elektronen-Synchrotron (DESY, Hamburg) at beamline P62 beamline. The X-ray energy was set to 18 keV with a beam size of 0.2 × 0.2 mm² at the sample position. The sample-to-detector distance was 13 m and data were collected using a Dectris Eiger2 X 9M detector (3108 × 3262 pixels, pixel size 75 × 75 µm²) operated in vacuum. The exposure time was 1 s per frame. For SAXS measurements, quartz glass capillaries (Hilgenberg GmbH) with an inner diameter of 0.5 mm were filled with 100 µL of DNA origami crystal in buffer (1 x TAE, 25 mM MgCl_2_). Samples were allowed to sediment for 15–30 min or centrifuged for 2 min at 500 rcf, and SAXS measurements were performed on the sedimented phase. To vary the ethanol content, the supernatant was removed and replaced with 100 µL of ethanol-containing buffer (12.5%, 25%, 50%, or 75% v/v) or back to buffer.

#### In-house SAXS experiments

Additional SAXS measurements were performed using an in-house Mo X-ray SAXS setup. The X-ray energy was 17.4 keV and the beam size at the sample position was 1.0 × 1.0 mm². The sample-to-detector distance was approximately 2.5 m. Data were recorded using a Dectris Pilatus 3R 300K detector (487 × 619 pixels, pixel size 172 × 172 µm²). The sample-to-detector distance and beam center position were calibrated using silver behenate powder. For these measurements, quartz capillaries were filled with 100 µL of sample. Ethanol-containing samples were prepared prior to loading by mixing the DNA origami solution with ethanol-containing buffer in an Eppendorf tube.

## Author Contributions

A.V.B. prepared silicified D NA o rigami c rystals a nd c arried o ut a ll i maging a nd corresponding data analysis with support from N.K.. T.K. carried out all SAXS experiments and corresponding data analysis. B.N. and A.H-J. supervised the study and provided funding. A.H.-J. and A.V.B. conceived the study. The manuscript was written through contributions of all authors. All authors have given approval to the final version of the manuscript.

## Notes

The authors declare no conflict of interest.

## Acknowledgements

The authors greatly acknowledge Deutsches Elektronen-Synchrotron P62 SAXSMAT beamline at PETRA III (Hamburg, Germany), and the beamline scientist Xiao Sun. The authors would also like to thank Marianne Braun and Ursula Weber for assistance with TEM imaging.

## Abbreviations

SAXS: small angle X-ray scattering
TEM: transmission electron microscopy

## Footnotes

1 A constant amount of divalent salt throughout all experiments involving organic solvents is important to be able to attribute the observed effects solely to the ethanol.

## References

1. Liu, K., Ma, C., Göstl, R., Zhang, L. & Herrmann, A. Liquefaction of Biopolymers: Solvent-free Liquids and Liquid Crystals from Nucleic Acids and Proteins. Acc. Chem. Res. 50, 1212–1221 (2017).

2. Brogan, A. P. S. Preparation and application of solvent-free liquid proteins with enhanced thermal and anhydrous stabilities. New Journal of Chemistry 45, 6577– 6585 (Apr. 2021).

3. Castro, G. R. & Knubovets, T. Homogeneous Biocatalysis in Organic Solvents and Water-Organic Mixtures. Critical Reviews in Biotechnology 23, 195–231 (2003).

4. Stepankova, V. et al. Strategies for Stabilization of Enzymes in Organic Solvents. ACS Catal. 3, 2823–2836 (2013).

5. Zhao, H. What do we learn from enzyme behaviors in organic solvents? – Structural functionalization of ionic liquids for enzyme activation and stabilization. Biotechnology Advances 45, 107638 (2020).

6. Stuart, M. A. C. et al. Emerging applications of stimuli-responsive polymer materials. Nature Materials 9, 101–113 (2010).

7. Li, J. & Mooney, D. J. Designing hydrogels for controlled drug delivery. Nature Reviews Materials 1 (2016).

8. Koetting, M. C., Peters, J. T., Steichen, S. D. & Peppas, N. A. Stimulus-responsive hydrogels: Theory, modern advances, and applications. Materials Science and Engineering: R: Reports 93, 1–49 (2015).

9. Roy, D., Cambre, J. N. & Sumerlin, B. S. Future perspectives and recent advances in stimuli-responsive materials. Progress in Polymer Science 35. Special Issue on Stimuli-Responsive Materials, 278–301 (2010).

10. Imran, A. B., Seki, T. & Takeoka, Y. Recent advances in hydrogels in terms of fast stimuli responsiveness and superior mechanical performance. Polymer Journal 42, 839–851 (2010).

11. Li, X. & Gong, J. P. Design principles for strong and tough hydrogels. Nature Reviews Materials 9, 380–398 (2024).

12. Rothemund, P. W. K. Folding DNA to create nanoscale shapes and patterns. Nature 440, 297–302 (2006).

13. Krishnan, Y. & Simmel, F. C. Nucleic Acid Based Molecular Devices. Angewandte Chemie International Edition 50, 3124–3156 (2011).

14. Seeman, N. & Sleiman, H. DNA nanotechnology. Nature Reviews Materials 3, natrevmats201768 (Nov. 2017).

15. Gerling, T., Wagenbauer, K. F., Neuner, A. M. & Dietz, H. Dynamic DNA devices and assemblies formed by shape-complementary, non–base pairing 3D components. Science 347, 1446–1452 (2015).

16. Marras, A. E., Zhou, L., Su, H.-J. & Castro, C. E. Programmable motion of DNA origami mechanisms. Proceedings of the National Academy of Sciences 112, 713–718 (2015).

17. Yu, Z. et al. Compliant DNA Origami Nanoactuators as Size-Selective Nanopores. Advanced Materials 36, 2405104 (2024).

18. Zhang, T. et al. 3D DNA Origami Crystals. Advanced Materials 30, 1800273 (2018).

19. Wang, Y. et al. DNA origami single crystals with Wulff shapes. Nature Communications 12 (2021).

20. Posnjak, G. et al. Diamond-lattice photonic crystals assembled from DNA origami. Science 384, 781–785 (2024).

21. Wang, S.-T. et al. Designed and biologically active protein lattices. Nature Communications 12 (2021).

22. Yan, X. et al. Dynamically Reconfigurable DNA Origami Crystals Driven by a Designated Path Diagram. J. Am. Chem. Soc. 145, 3978–3986 (2023).

23. Ma, N. et al. Environment-Resistant DNA Origami Crystals Bridged by Rigid DNA Rods with Adjustable Unit Cells. Nano Letters 21. PMID: 33821653, 3581–3587 (2021).

24. Liu, X., Zhang, F. & Jing, X. Complex silica composite nanomaterials templated with DNA origami. Nature, 593–598 (2018).

25. Nguyen, L., Döblinger, M., Liedl, T. & Heuer-Jungemann, A. DNA-Origami-Templated Silica Growth by Sol–Gel Chemistry. Angewandte Chemie International Edition 58, 912–916 (2019).

26. Ober, M. F., Baptist, A., Wassermann, L., Heuer-Jungemann, A. & Nickel, B. In situ small-angle X-ray scattering reveals strong condensation of DNA origami during silicification. Nature Communications 13, 5668 (2022).

27. Wassermann, L. M., Scheckenbach, M., Baptist, A. V., Glembockyte, V. & Heuer-Jungemann, A. Full Site-Specific Addressability in DNA Origami-Templated Silica Nanostructures. Advanced Materials 35, 2212024 (2023).

28. Nakano, S. & Sugimoto, N. The structural stability and catalytic activity of DNA and RNA oligonucleotides in the presence of organic solvents. Biophysical Reviews 8, 11–23 (2016).

29. Enlund, E., Julin, S., Linko, V. & Kostiainen, M. A. Structural stability of DNA origami nanostructures in organic solvents. Nanoscale 16, 13407–13415 (28 2024).

30. Nguyen, M.-K. et al. Ultrathin Silica Coating of DNA Origami Nanostructures. Chem. Mater. 32, 6657–6665 (2020).

31. Wang, Y., Ran, S., Man, B. & Yang, G. Ethanol induces condensation of single DNA molecules. Soft Matter 7, 4425–4434 (9 2011).

32. Bonincontro, A., Cametti, C., Nardiello, B., Marchetti, S. & Onori, G. Dielectric behavior of DNA in water–organic co-solvent mixtures. Biophysical Chemistry 121, 7–13 (2006).

33. Stanley, C. & Rau, D. C. Preferential Hydration of DNA: The Magnitude and Distance Dependence of Alcohol and Polyol Interactions. Biophysical Journal 91, 912– 920 (2006).

34. Manning, G. S. Electrostatic free energy of the DNA double helix in counterion condensation theory. Biophysical Chemistry 101**-**102. Special issue in honour of John A Schellman, 461–473 (2002).

35. Bustingorry, S. & Jagla, E. A. Pressure-induced amorphization, crystal-crystal transformations, and the memory glass effect in interacting particles in two dimensions. Phys. Rev. B 71, 224119 (22 June 2005).

36. Peral, I. & Iñiguez, J. Amorphization Induced by Pressure: Results for Zeolites and General Implications. Phys. Rev. Lett. 97, 225502 (22 Nov. 2006).

37. Du, H., Pan, H. & Dshemuchadse, J. Pressure-driven solid–solid phase transformations of isotropic particles across diverse crystal structure types. Phys. Rev. Mater. 9, 033401 (3 Mar. 2025).

38. Quan, Z. et al. Pressure-Induced Switching between Amorphization and Crystallization in PbTe Nanoparticles. Nano Lett. 13, 3729–3735 (2013).

39. He, Y. et al. High spectral resolution of gamma-rays at room temperature by perovskite CsPbBr3 single crystals. Nature Communications 9 (2018).

40. Kirschner, M. S. et al. Photoinduced, reversible phase transitions in all-inorganic perovskite nanocrystals. Nature Communications 10 (2019).

41. Khan, T., Baranets, S., Gartia, M. R., Wang, J. & Sharma, J. Mapping and Characterization of Local Structures of CsPbBr3. ACS Omega 9 (2024).

42. Feng, D. et al. Stable metal-organic frameworks containing single-molecule traps for enzyme encapsulation. Nature Communications 6, 5979 (2015).

43. Wang, C. & Liao, K. Recent Advances in Emerging Metal– and Covalent–Organic Frameworks for Enzyme Encapsulation. ACS Applied Materials & Interfaces 13. PMID: 34809426, 56752–56776 (2021).

44. Jun, H. et al. Automated Sequence Design of 3D Polyhedral Wireframe DNA Origami with Honeycomb Edges. ACS Nano 13, 2083–2093 (2019).

45. Douglas, S. M. et al. Rapid prototyping of 3D DNA-origami shapes with caDNAno. Nucleic Acids Research 37, 5001–5006 (June 2009).

46. Schindelin, J. et al. Fiji: an open-source platform for biological-image analysis. Nature Methods 9, 676–682 (2012).

