## Supplementary Information for "Capture and Release Driven by Reversible Compaction of Silicified DNA Origami Crystals in Water–Ethanol Mixtures"

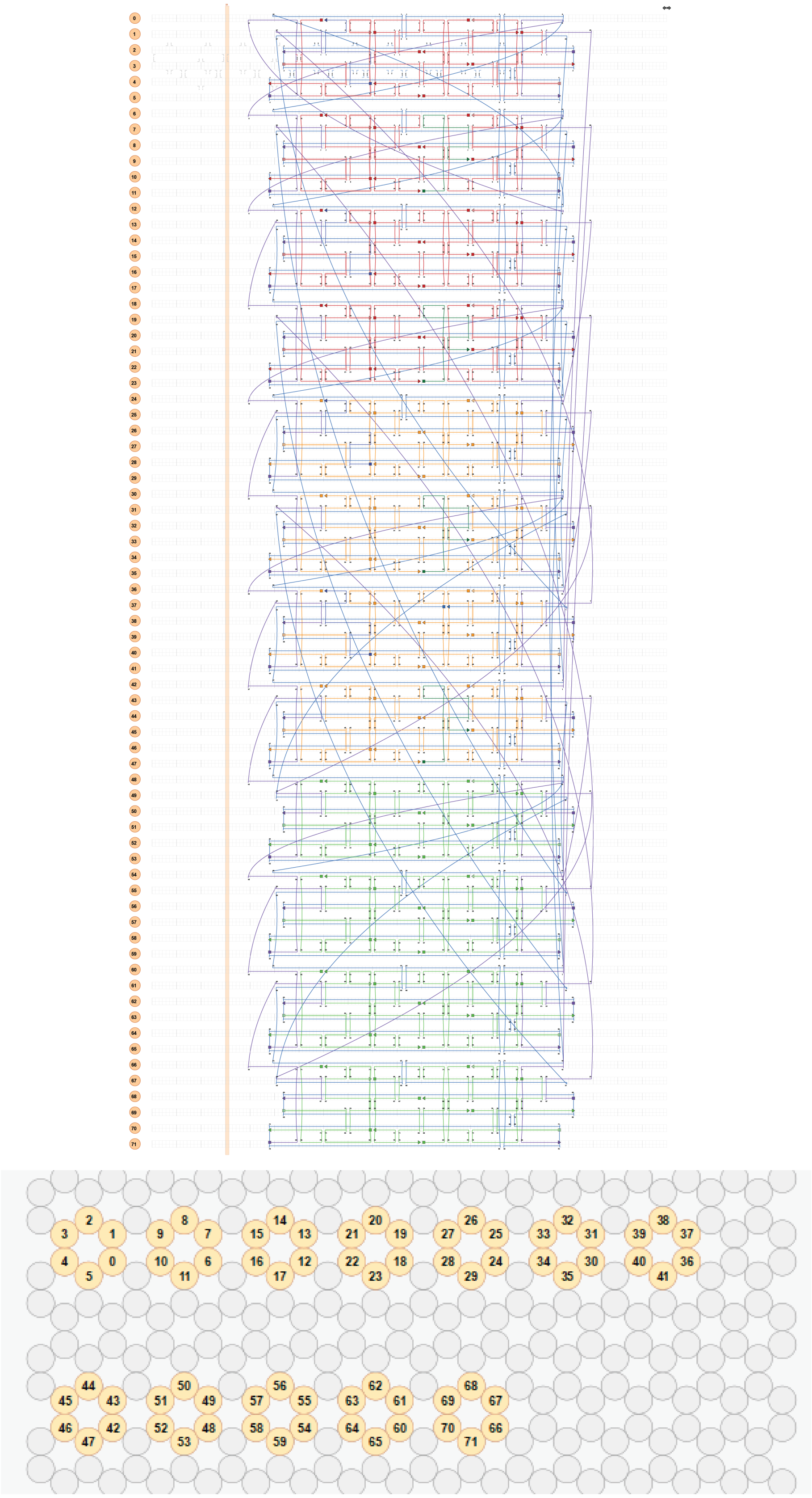


Figure S1: **caDNAno [1] design file for the DNA origami octahedra.** The staples that were extended for the attachment of Cy5-modified or biotin-modified anti-handles are marked in dark green or dark blue, respectively. The long scaffold strand is shown in a lighter blue.

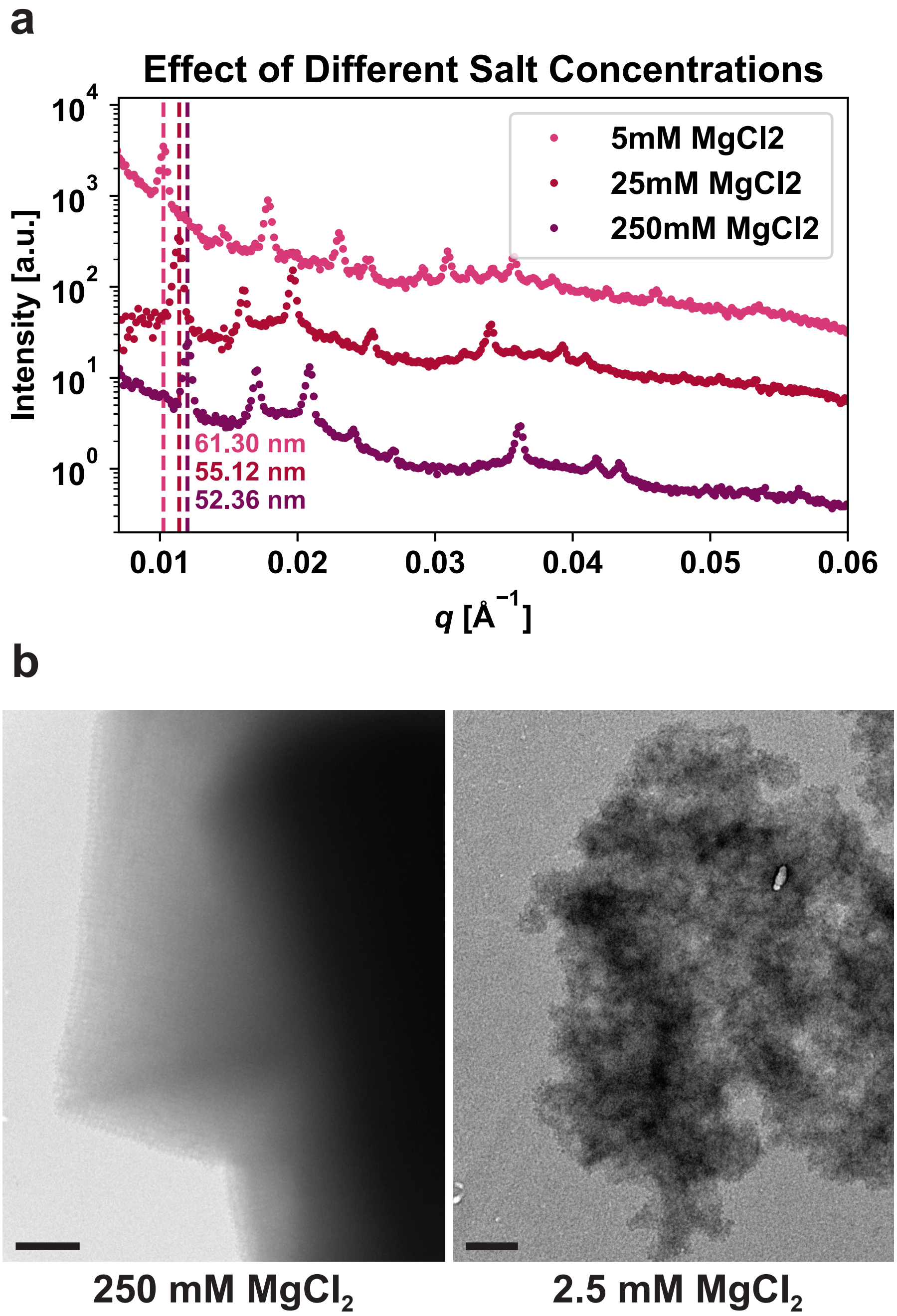


Figure S2: **Influence of $MgCl_2$ concentration on the lattice constant of simple cubic DNA origami crystals.** (a) The SAXS measurements for different $MgCl_2$ concentrations show the expected trend towards smaller lattice constants for a strongly increased amount of $MgCl_2$ and towards larger lattice constants for a decreased amount of $MgCl_2$. (b) TEM micrographs showing the retained lattice order upon increase of the $MgCl_2$ content to 250 mM and the disassembly of the lattice upon reduction of the $MgCl_2$ concentration to 2.5 mM. Scale bars: 0.5 µm

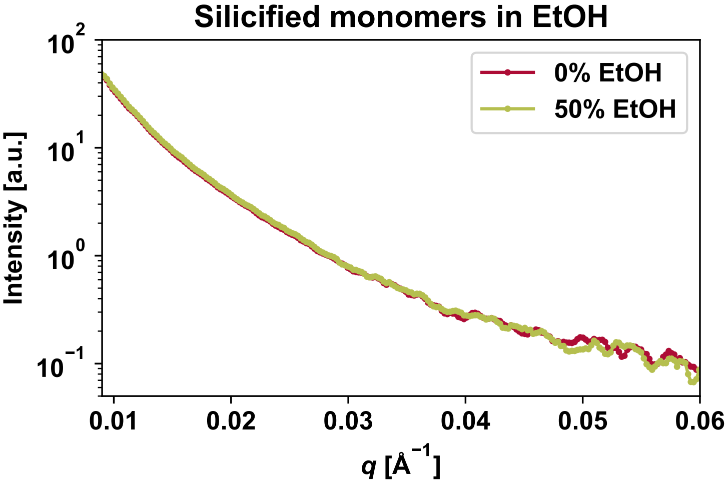



Figure S3: **SAXS curves of silicified octahedral monomers in standard buffer and in 50% ethanol.** The data do not show a noticeable influence of the incubation in an organic solvent on the hybrid nanostructures.

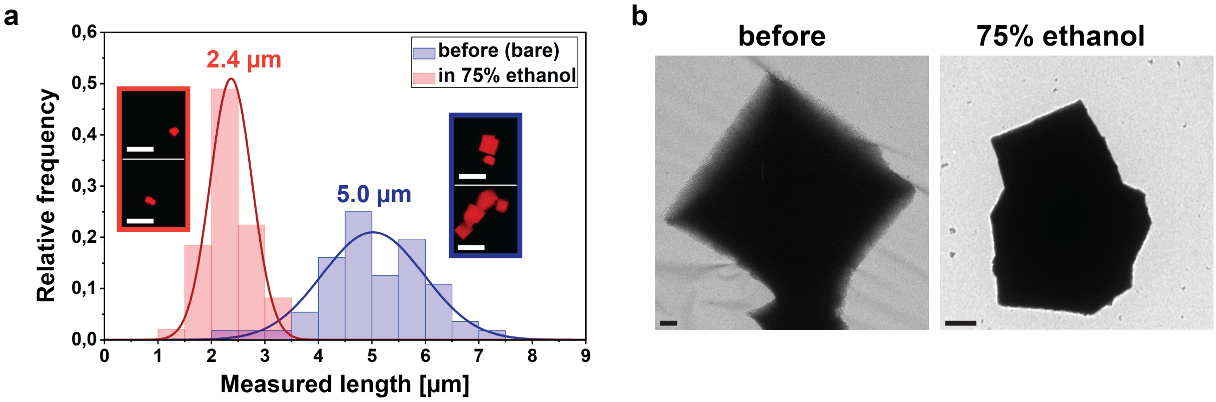



Figure S4: **Behaviour of bare DNA origami crystals upon exposure to 75% ethanol.** (a) Histogram depicting the size distributions of bare DNA origami crystals before and after incubation in 75% ethanol, together with representative images from confocal microscopy (5.0 µm ± 0.9 µm → 2.4 µm ± 0.4 µm). Scale bars: 10 µm. (b) Exemplary TEM images showing bare crystals before and after exposure to 75% ethanol. Scale bars: 0.5 µm. The data suggest that the ultrathin monomer silicification (see Figures 1-4, main text) does not significantly affect the contraction behaviour of the crystals and just stabilizes the monomers against degradation.

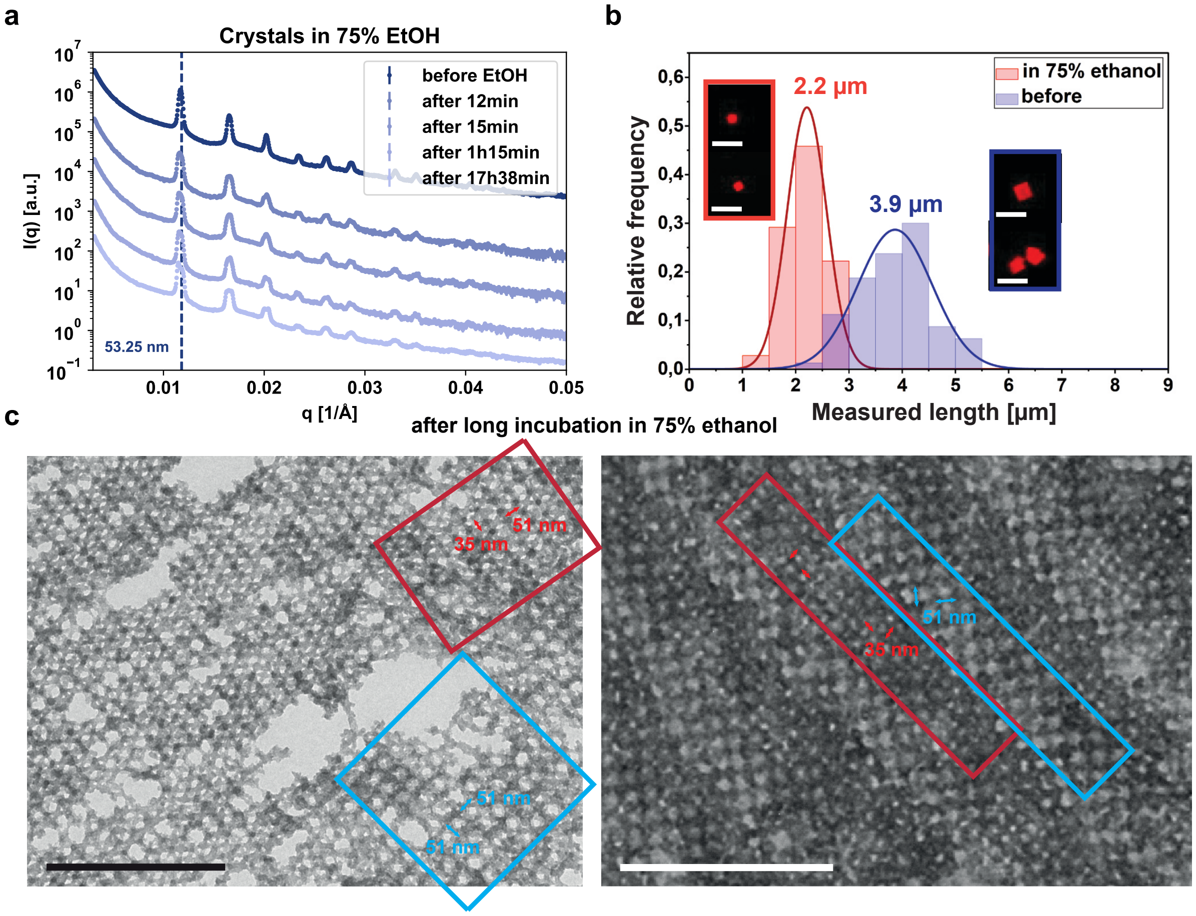


Figure S5: **Behaviour of DNA origami crystals with a thin silica coating upon contact with 75% ethanol.** (a) Time-resolved SAXS data (b) Histogram showing the shrinkage of the crystals after 1 d of incubation in 75% ethanol, together with representative images from confocal microscopy (3.9 µm ± 0.7 µm → 2.2 µm ± 0.4 µm). Scale bars: 10 µm. (c) TEM micrographs of crystal slices after the incubation of the entire crystals in 75% ethanol for 1 d. The slices exhibit an alternating pattern with different spacings between neighboring monomers in adjacent regions. Scale bars: 0.5 µm.

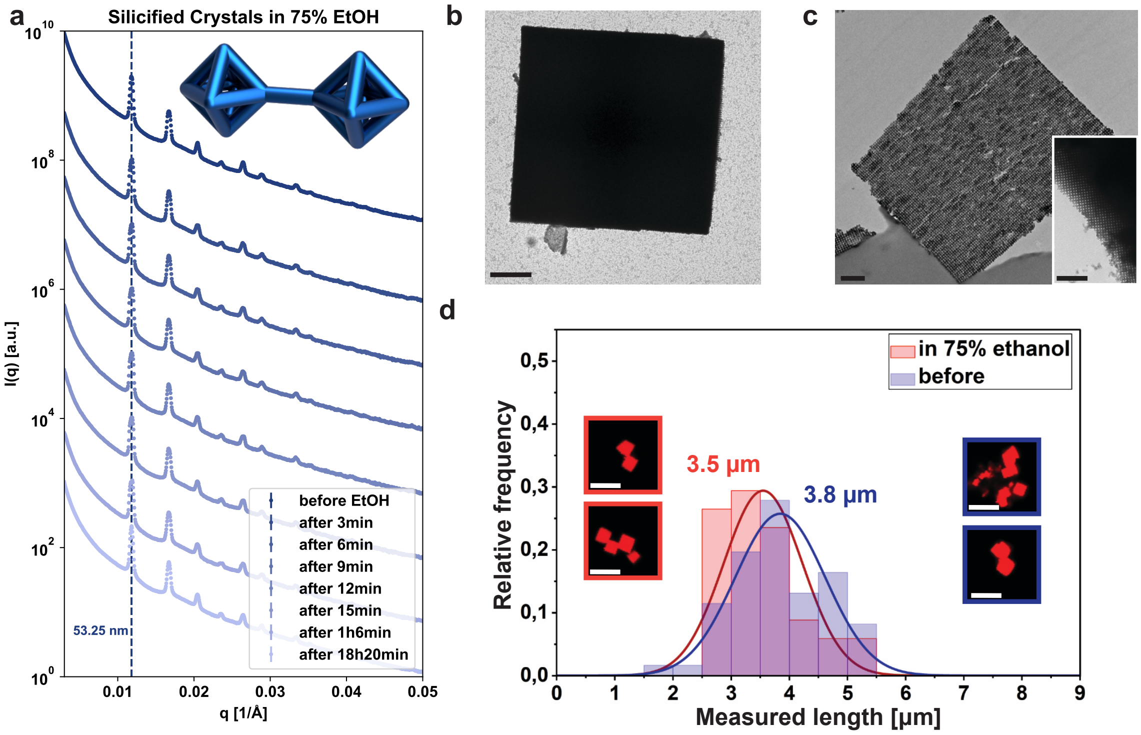


Figure S6: **Investigation of the behavior of crystals with a thick silica coating.** (a) Time-resolved SAXS patterns of fully silicified DNA origami crystals in 75% EtOH. In contrast to non-silicified samples, the silica coating also covers the connecting DNA linkers, preventing lattice contraction. (b) TEM image of a crystal with thick post-assembly silicification. (c) TEM images of crystal slices showing the preserved ordered arrangement of the building units. Scale bars: 0.5 µm. (d) Histogram confirming the protection of the structures against the ethanol-induced contraction and representative images from confocal microscopy (3.8 µm $\pm$ 0.8 µm $\rightarrow$ 3.5 µm $\pm$ 0.7 µm). Scale bars: 10 µm.

Thus far, silicification was only employed to stabilize the monomers, leaving uncoated connector regions between the individual monomers. Additionally, it was tested whether a significantly thicker silica coating, this time covering the entire crystal and any dsDNA regions, could prevent contraction. In our previous study, we found a condensation effect on DNA origami nanostructures upon silicification in solution, due to the expulsion of water from the solvent channels within the structures. [2] Therefore, a thick silica coating was also hypothesized to have a slightly contracting effect on the crystal structures. To test this hypothesis and to investigate the response of silicified crystals to exposure to a significant concentration of ethanol, we applied a silica coating to crystals after their assembly from bare DNA origami monomers (see **Figures S5** and **S6**).

The experimental results for crystals silicified after polymerization show a strong dependence on the thickness of the applied silica coating (see Methods for details). A relatively thin silicification of the crystals did not fully stabilize the structures against ethanol-induced contraction and a size reduction of the crystals by 44 % was still observed in the microscopy images. Nevertheless, the presence of Bragg peaks in the SAXS data even after more than 17 h of incubation in 75% ethanol confirms the retained crystalline order within the assemblies. However, a broadening and splitting of the peaks in the SAXS curves was observed quickly after the beginning of the exposure to the ethanol (**Figure S5b**), suggesting a minor disruption of the internal crystal structure and a deviation from a perfect simple cubic lattice. To have a closer look at the internal structure of such hybrid assemblies after ethanol treatment, thin sections from silicified crystals exposed to 75% ethanol were imaged using TEM. Interestingly, the crystal slices exhibit a 'wave-like' pattern, where alternating regions with different spacings between the octahedra are found. The observed pattern and the measured distances between neighboring octahedra therein suggest a partial re-ordering of the building blocks into an edge-to-edge configuration in the closer packed regions, while the octahedra are still in a vertex-to-vertex configuration in the other regions, resulting in a 'mixed-phase' assembly that explains the moderate reduction in overall size of the crystals. In **Figure S6b**, time-resolved SAXS measurements show the retained Bragg peaks of hybrid crystal structures with a very thick silica coating even after 17 h of incubation in 75% ethanol. These results imply that a strong silicification of the entire crystal structures can indeed protect them against compaction and the re-organization of the monomers into an amorphous arrangement. TEM images of slices of such silicified crystals confirm a regular and ordered crystalline arrangement of the octahedral monomers, even after ethanol treatment. Interestingly, the lattice constant of the measured structures was found to be slightly smaller than that of crystals consisting of monomers with an ultrathin silica coating (53 nm vs 57 nm), hinting at a small condensation effect of the silicification as predicted.

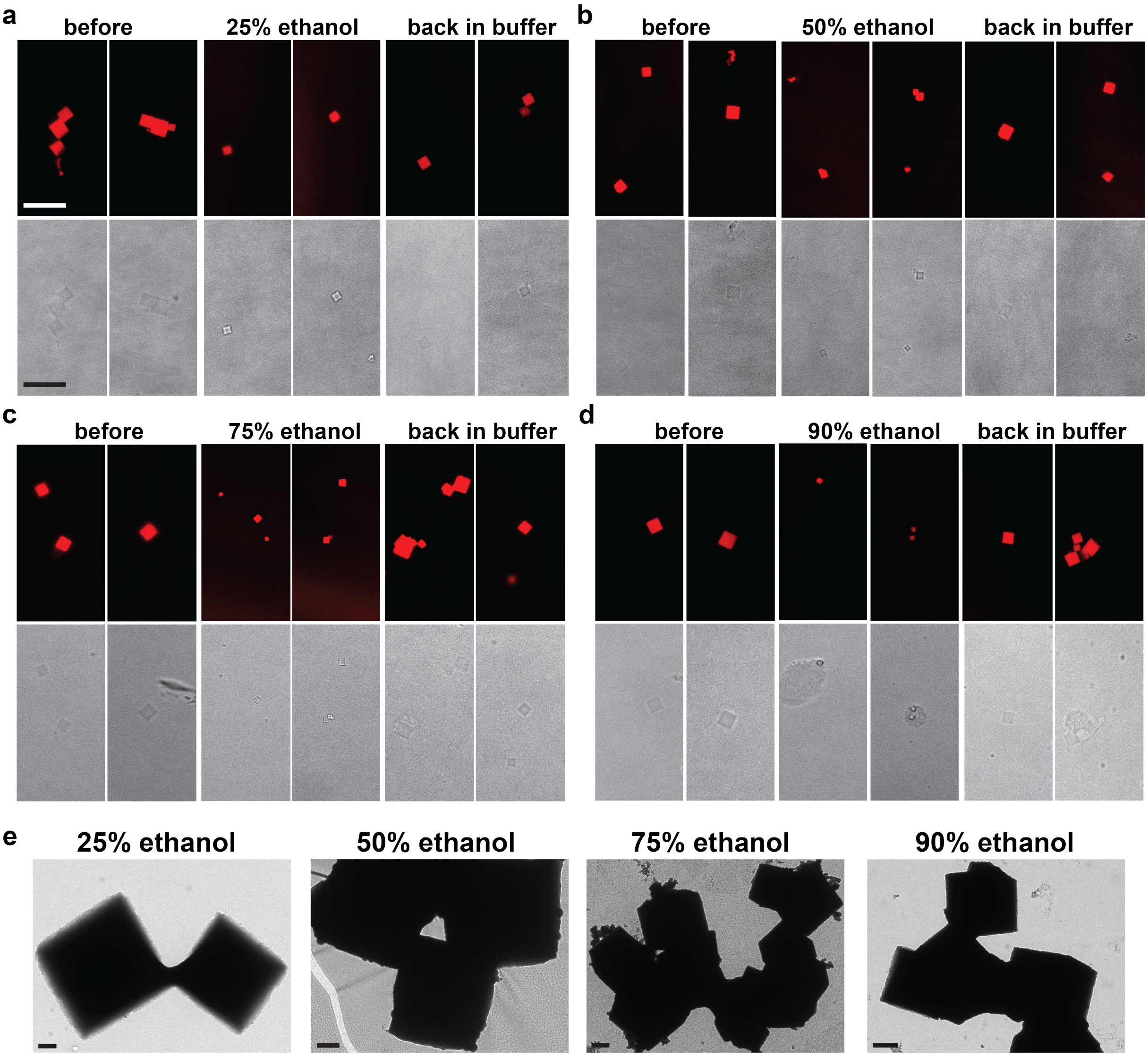



Figure S7: **Additional data for the incubation of DNA origami crystals with silicified monomers in solutions with different proportions of ethanol.** Representative images from confocal microscopy for the experiments with 25% ethanol (a), 50% ethanol (b), 75% ethanol (c) and 90% ethanol (d). Scale bars: 20 µm. The brightfield images clearly show the increased density upon crystal contraction. (e) TEM micrographs showing the DNA origami crystals with silicified monomers after their incubation in different ethanol-containing solutions. Scale bars: 0.5 µm.

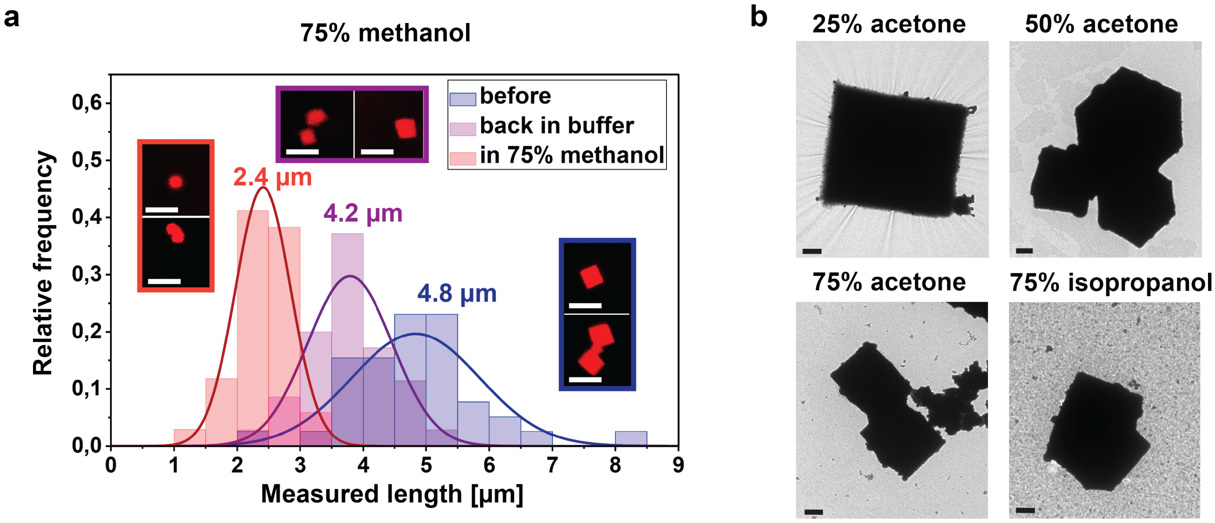


Figure S8: **Contraction of DNA origami crystals with silicified monomers in response to other solvents.** (a) Histogram depicting the size distribution of the crystals before and after the incubation in 75% methanol as well as after their resuspension in buffer with methanol ((4.8 µm ± 1.0 µm → 2.4 µm ± 0.4 µm → 3.8 µm ± 0.7 µm)). Scale bars: 10 µm. (b) Representative TEM micrographs showing the effect of an exposure of the crystals to different amounts of acetone or 75% isopropanol. Scale bars: 0.5 µm. While isopropanol, acetone and methanol differ rather strongly in their relative polarity (compared to water), the former two solvents have relatively similar dielectric constants with that of methanol being slightly higher. Isopropanol and acetone appear to shrink the crystal sizes to a similar extent as ethanol, while the contraction in methanol tends to be slightly less than that in ethanol, suggesting that the dielectric constant of the respective solvent in comparison to that of water is a good indicator of the strength of the compaction effect of that solvent.

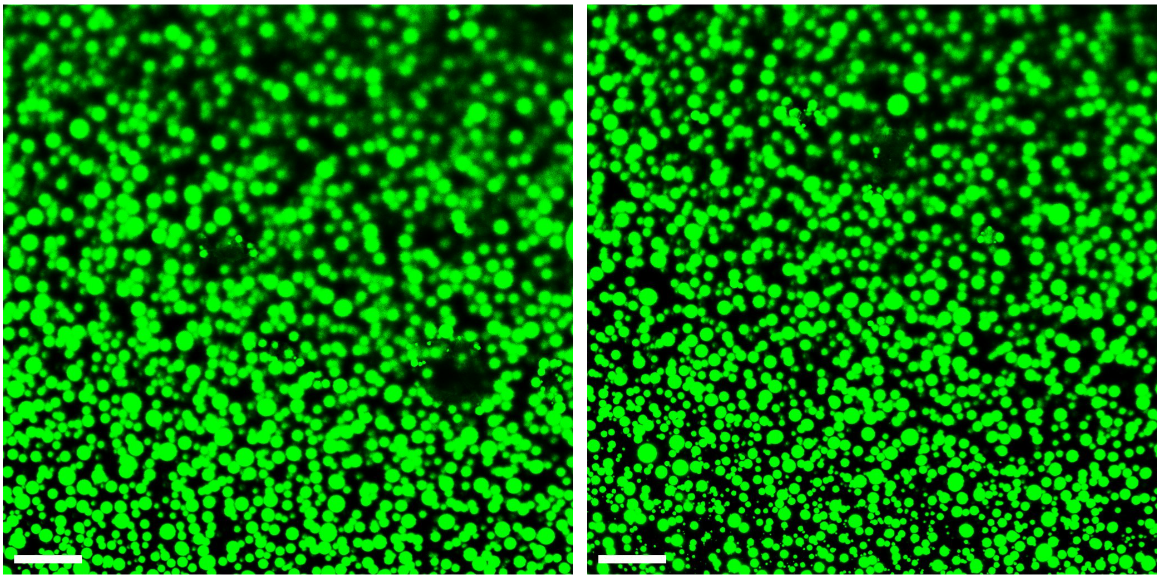

Figure S9: **Behavior of dextrans in ethanol.** Confocal microscopy images of dextrans in 75% ethanol, showing the globular shape of the dextrans. Scale bars: 20 µm.
